# Auditing molecular transition boundaries on binned disease axes: an artefact class that passes all three published gates, and a grid that forces the position

**DOI:** 10.64898/2026.12.10.772996

**Authors:** YoungOuk Kim, WooMyung Heo, Se Jin Park, YoungChul Kim, Ye Eun Cho

## Abstract

**Background:** Single-nucleus atlases of the diseased human brain are routinely ordered along a binned pathological axis, and a molecular transition is then read off it. The claim this produces is rarely interrogated afterwards, and what it has to pass has never been established. We define an audit with five sequential gates (observability, specificity, component independence, donor stability, and region or cohort recovery), calibrate it against ground truth, and then turn it on a boundary we had reported ourselves.

**Results:** On synthetic panels on the published benchmark grid, with donor yields resampled from the cohort, the audit certifies planted boundaries in all 16 replicates and rejects five artefact classes, one of which passes all three previously published gates there and is caught only by the donor gate; on the cohort’s own grid, whose bins hold 3 to 19 donors, support catches it as well. On the fixed 44-marker astrocyte panel in SEA-AD middle temporal gyrus where we had reported a panel-specific transition at CPS 0.207, the audit localizes the same boundary and finds it partly observable: it survives dropping the 23 unadjudicable markers, but one donor of 84 moves it past the donor gate and 753 of 1,000 expression-matched random panels fall within 0.05 CPS of it. The p-value we previously reported, below 0.001, arises because the observation was a clustering boundary and the null a principal-component breakpoint; scored like for like the value is 0.753. The cause is structural: reading a boundary at the first change of cluster label lands on the first midpoint for two-thirds of random nine-bin labellings and for 99.9% of pure-noise draws on this grid. The same audit on neuropathological staging returns a different position, so the audit is not vacuous.

**Conclusions:** Three things follow for any analysis that reports a transition on a binned disease axis. Build the permutation null from the statistic that will be reported. Report donors per bin and not only nuclei: the imbalance determines where a clustering boundary lands. Test components for mutual redundancy before counting them as consensus. A boundary reported without these is a position, not a finding.

## Background

Single-nucleus and single-cell atlases of the ageing and diseased human brain now routinely stratify donors by pathological burden or order them along a continuous pathological axis [1–3] and ask when, along that progression, a molecular program changes. The Seattle Alzheimer’s Disease Brain Cell Atlas (SEA-AD) provides such an axis, a continuous pseudo-progression score (CPS) derived from quantitative neuropathology [4]. Analyses built on axes of this kind [5,6] frequently report a transition: a position at which a set of markers changes behaviour.

A reported transition is a claim about where something happens, and claims of that form are unusually easy to produce. The axis is estimated rather than observed; the donors, which are the unit of replication [7–9], are binned, and the bins are rarely balanced; the detection limit of single-nucleus data removes a substantial fraction of the transcriptome from consideration without announcing that it has done so; and change-point algorithms [10,11], asked for a single break in a short vector of bin means, return a position whether or not one is there. None of this is hidden, and none of it is routinely checked.

What is missing is not a better detector but a procedure for interrogating a detection after it has been made. We set out to build one, to calibrate it against ground truth, and then to apply it to a boundary of our own rather than to someone else’s — because a procedure that has only ever confirmed its authors’ findings has not been tested in the direction that matters.

Here we define that audit, exercise it on synthetic panels in which the answer is known, and then run it on a fixed 44-marker reactive-astrocyte panel [12,13] in SEA-AD middle temporal gyrus astrocytes, where we had previously localized a transition at CPS 0.207 and reported it as panel-specific at p < 0.001 in a preprint [14]. The audit does not confirm that finding. It localizes the same boundary, shows that most of the usual objections do not account for it, and then shows that the position is one that matched random panels return three times in four. We trace that p-value to its construction, characterize the structural cause, and close by running the same audit on a threshold the atlas authors themselves report [4], which the procedure does not reject in the same way.

## Results

### An audit with five gates, calibrated against ground truth

The audit takes a reported boundary and passes it through five gates in order (Figure 1a). G1, observability, asks which markers in the panel are detected above a fixed floor, above the measured ambient background, and in enough donors to carry a donor-level statistic. G2, specificity, asks whether the boundary is absent from expression-matched random panels scored on the same statistic as the observation. G3, independence, asks whether the components that agree on the boundary constitute separate evidence. G4, donor stability, asks whether the boundary survives removal of any single donor and a donor-level bootstrap. G5, region or cohort, asks whether it is recovered where cell-type composition permits the same question.

**Figure 1.**
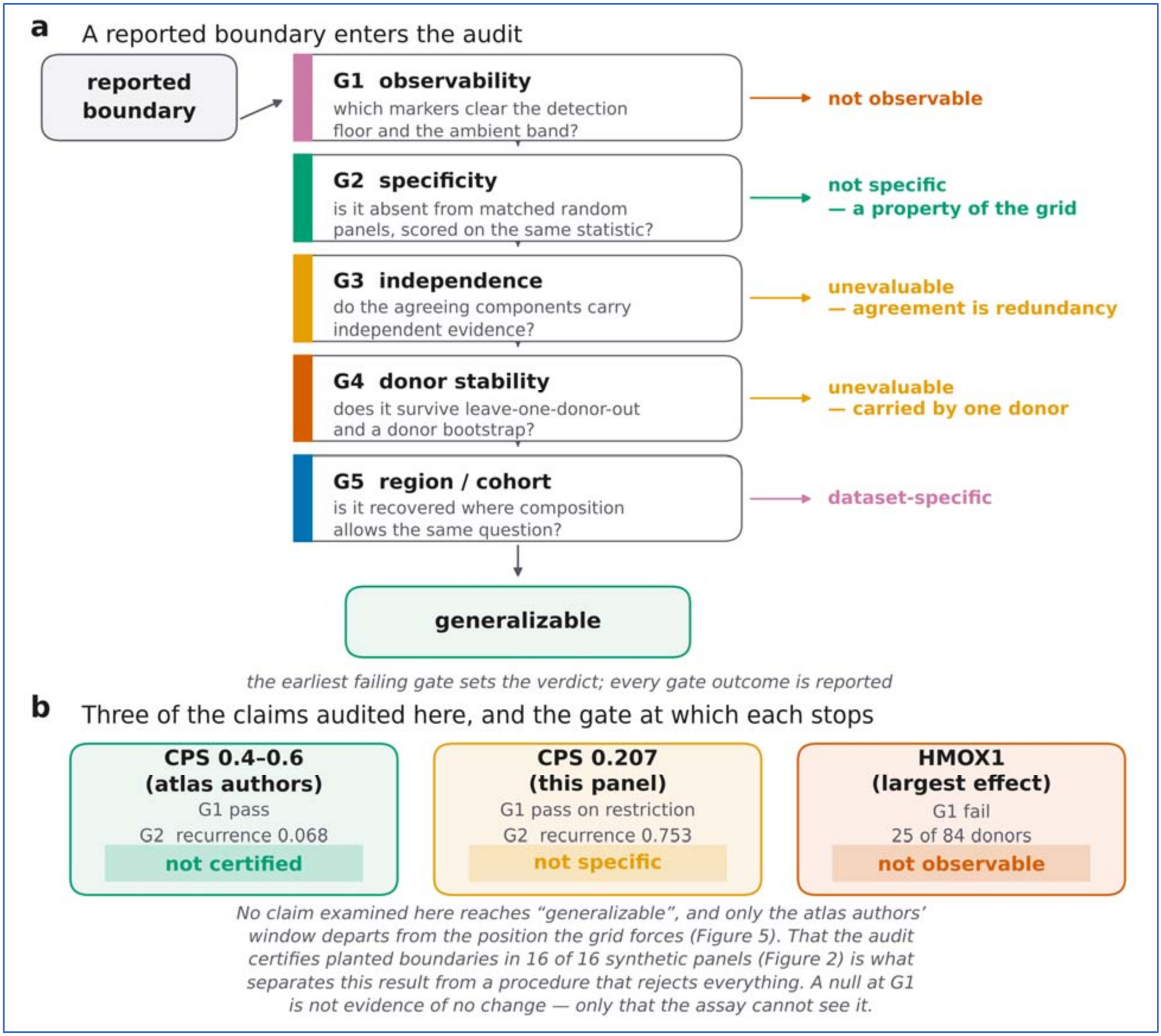
The audit, its exits, and where this paper’s own claims stop. (a) A reported boundary passes through five gates in order; the earliest failing gate sets the verdict and every gate outcome is reported. Specificity precedes the questions about redundancy and donors because a position that matched noise also returns is not worth interrogating further. The exits are distinct claims: the assay cannot measure it (not observable), the position is what the procedure returns anyway (not specific), the evidence offered does not establish it (unevaluable), or it holds here but does not transfer (dataset-specific). (b) Three of the claims audited here and the gate at which each stops; Table 1 lists all five. No claim reaches generalizable. That the audit certifies planted boundaries in 16 of 16 synthetic panels (Figure 2) is what separates this from a procedure that rejects everything. **Alt text:** Flow diagram of five gates in sequence with labelled exits, and below it three of the audited claims, each with the gate at which it stops.

**Table 1.** Audit outcome for every claim examined. The earliest failing gate sets the verdict; a dash marks a gate not reached or, for G5, not exercisable in a single cohort. Recurrence rates are scored on the observed statistic against 1,000 expression-matched random panels.

| **Claim** | **G1** | **G2 specific** | **G3 independent** | **G4 donor stable** | **G5** | **Verdict** |
|---|---|---|---|---|---|---|
| **CPS 0.207 boundary (this panel)** | pass (restricted to 21) | fail: recurrence 0.753 (0.705 restricted) | fail: Ward = k-means 84%; 10 of 16 effective | fail: 1 of 84 (H20.33.012 → 0.288); 95% bootstrap percentile range 0.196–0.491 | — | not specific |
| **Reported CPS 0.4–0.6 window (atlas authors)** | pass | fail: recurrence 0.068 | — | — | — | not certified; departs from the forced position |
| **HMOX1 as the leading boundary driver** | fail: 25 of 84 donors; spike is one donor, not covariate-explained | — | — | — | — | *not observable* |
| **Reported specificity of the 0.207 boundary (p < 0.001)** | — | null from PC1, observation from Ward | — | — | — | withdrawn |
| **Late split near CPS 0.54** | pass | fail: PC1 0.543, recurrence 0.244 | fail: the two CUSUM components are identical | — | — | not specific |

The order is not arbitrary. A position that matched noise also returns is not worth interrogating further, so specificity precedes the questions about redundancy and donors. The earliest failing gate sets the verdict, and the exits are distinct claims: a marker below the detection limit is not observable, a boundary reproduced by random panels is not specific, a boundary resting on redundant components or on one donor is unevaluable, and a boundary that fails to recover elsewhere is dataset-specific (Figure 1b). A null at G1 in particular is not evidence that a marker is unchanged, only that the assay cannot see it.

To establish that the gates do what they are meant to do, we planted boundaries of known provenance in synthetic donor-by-marker matrices built on the published benchmark grid of twenty equal bins, with per-donor astrocyte yields resampled from the cohort, then collapsed them to bins by the same nucleus-weighted averaging the analysis uses (Figure 2; Methods). The benchmark exercises four gates — support, specificity, leave-one-marker-out and leave-one-donor-out, which are the three previously published gates together with ours. G1 and G3 are not exercised there: G1 is a property of the assay rather than of a planted boundary, and G3, as set out below, is a property of the engine on a grid rather than a test a claim can pass. Five regimes follow our earlier benchmark: a real co-regulated localized step, a global expression offset shared by every background gene, a null panel, a monotone ramp, and a single-marker decoy. A sixth is new and is the reason the benchmark had to be rebuilt on donors: one high-yield donor in the bin below the planted step is shifted on every marker, so that the bin mean follows that donor, the bin separates from its neighbours, and clustering calls a boundary in a plausible position that nothing else in the panel carries.

**Figure 2.**
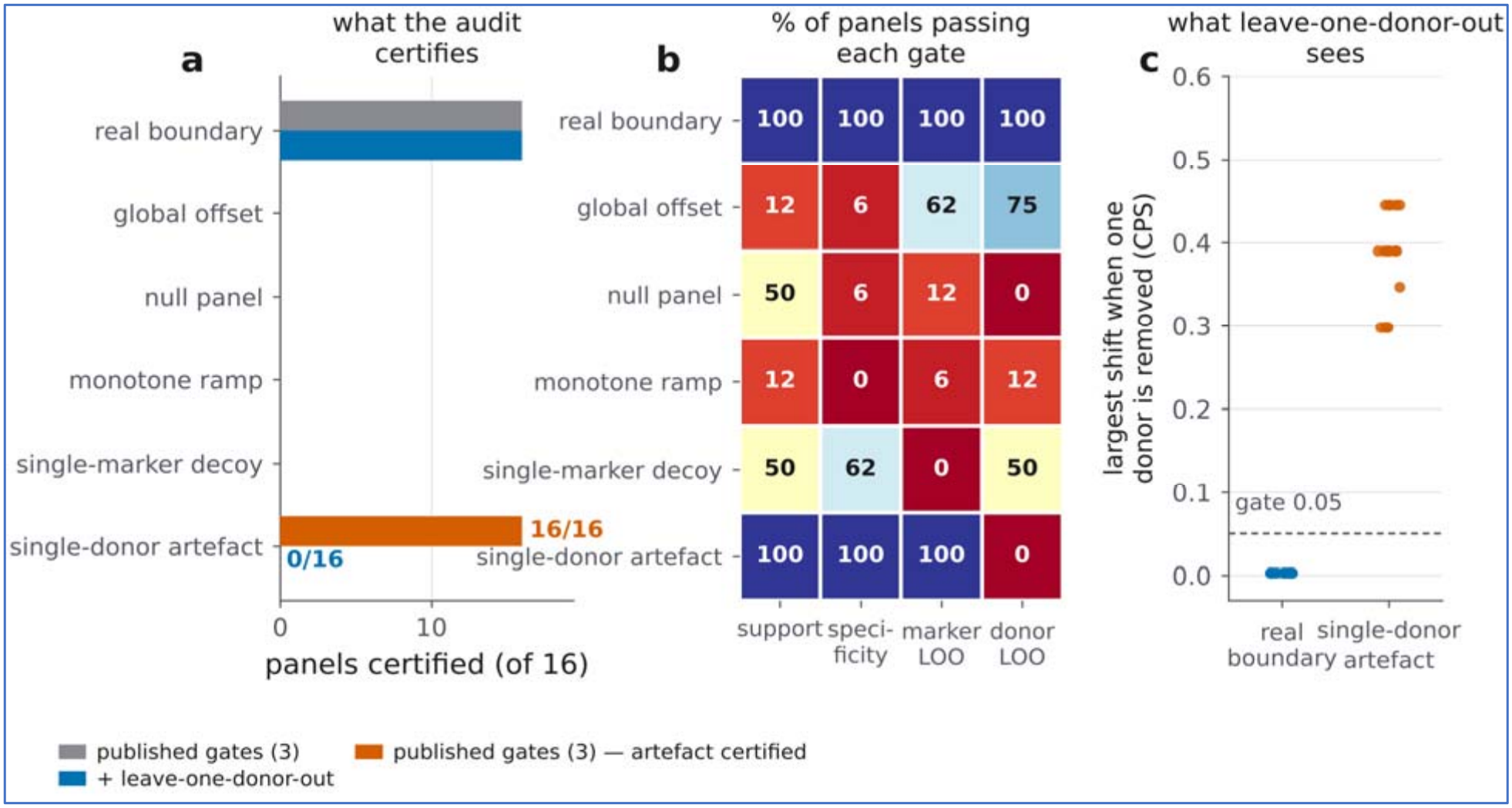
Ground-truth benchmark on the published benchmark grid. (a) Panels certified, of 16 replicates per regime, under the three previously published gates (grey) and with leave-one-donor-out added (blue). The single-donor artefact is certified by all three published gates and rejected by the donor gate. (b) Percentage of panels passing each gate. (c) Largest boundary shift on removal of one donor, for the real boundary and for the single-donor artefact; the dashed line is the gate at 0.05 CPS. Sensitivity 100%; specificity 80% with the published gates and 100% with the donor gate added. **Alt text:** Three panels: a grouped bar chart of panels certified per synthetic regime under the published gates and with the donor gate added; a heatmap of the percentage of panels passing each gate; and a dot plot of the largest boundary shift on removing one donor, with the 0.05 CPS gate marked.

Across 16 replicate panels per regime, the audit certified the real boundary in 16 of 16 and rejected the global offset, the null panel, the monotone ramp and the single-marker decoy in 16 of 16 each (Figure 2a). The single-donor artefact behaved differently. It passed support, specificity and leave-one-marker-out — all three of the previously published gates — in 100% of panels and was certified by those gates alone in 16 of 16 (Figure 2b). Leave-one-donor-out rejected it in 16 of 16, and the quantity that gate reads is the largest shift produced by removing any one donor: its median across the 16 panels is 0.390 CPS for the artefact against 0.003 for the real boundary (Figure 2c). No published gate is individually decisive: under them a structureless null panel still clears specificity in 6% of replicates and a single-marker decoy in 62% (Figure 2b). It is their conjunction that rejects those regimes, and the conjunction is what the single-donor artefact survives. Adding the donor gate raised specificity from 80% to 100% without changing sensitivity, which remained 100%. The audit is therefore not a procedure that rejects whatever it is given, and that fact is what makes the result below interpretable.

### The boundary is where the engine puts it, is partly observable, and one donor moves it

We took the observed panel from our own deposited bin matrix (Figure 3a) rather than rebuilding it, so that no preprocessing choice of ours stands between the earlier analysis and the audit. A Python transcription of the nine-algorithm engine reproduces 16 of the 19 previously reported components from that matrix to six decimals; the three that differ are the segmented-regression components, which depend on the R implementation and which the original analysis already reported as implementation-dependent. All results below use the 16 reproducible components. The engine localizes the transition at CPS 0.2068 (Ward, first boundary), with four of the 16 components within 0.05 CPS of it.

**Figure 3.**
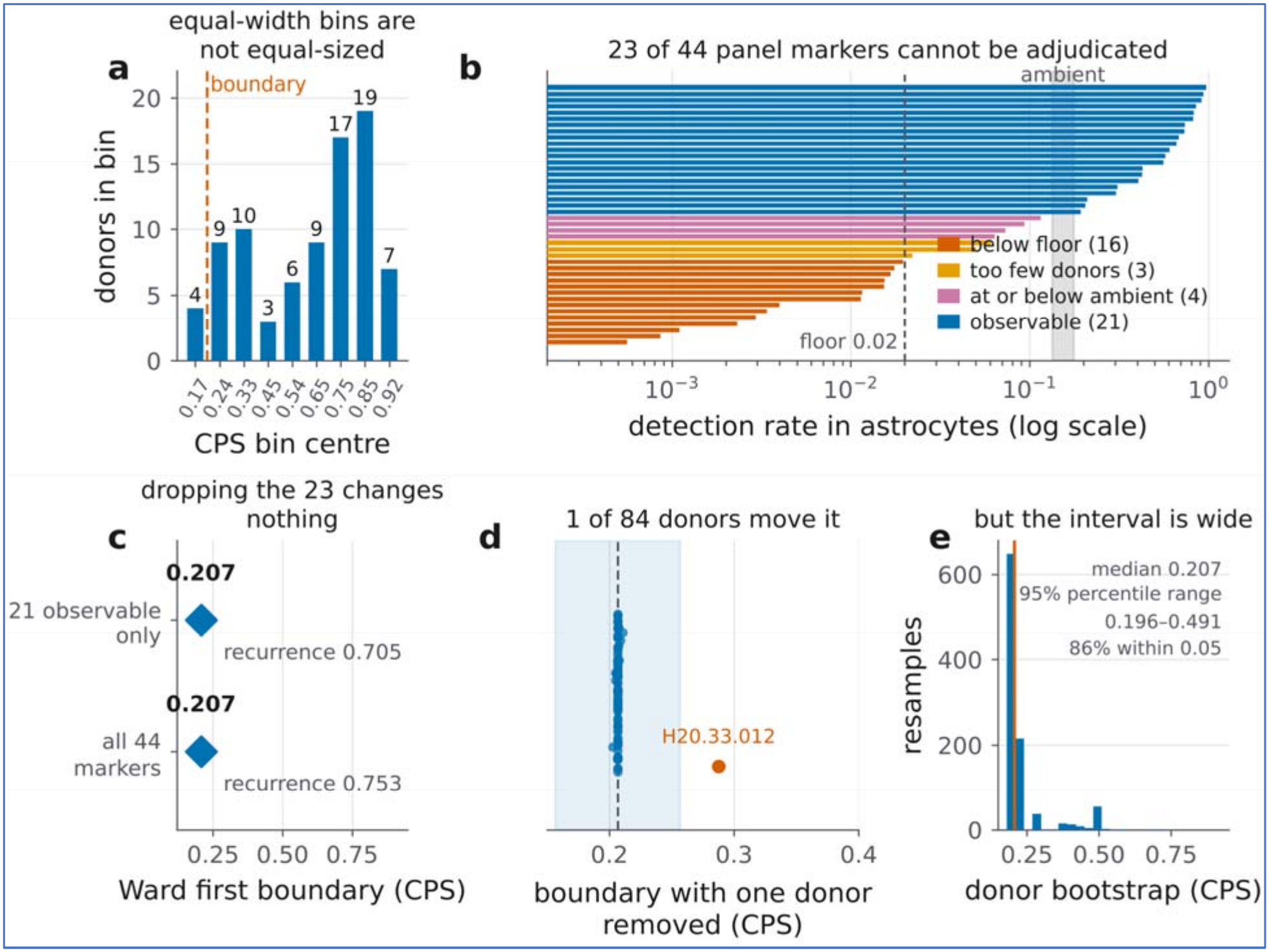
What the boundary survives, and the donor that moves it. (a) Donors per CPS bin; equal-width bins hold 3 to 19 donors, and the boundary separates a bin of four. (b) Detection rate of all 44 panel markers in astrocytes on a log scale, coloured by G1 verdict; the dashed line is the 0.02 floor and the shaded band the directly measured ambient range. (c) The Ward first boundary on all 44 markers and on the 21 observable markers, with the like-for-like recurrence rate for each. (d) Exhaustive leave-one-donor-out; one donor of 84 moves the boundary beyond the 0.05 CPS gate. (e) Donor bootstrap, 1,000 resamples. **Alt text:** Five panels: donors per CPS bin as a bar chart; detection rate of all 44 markers on a log axis coloured by observability verdict with the detection floor and ambient band marked; the boundary on all markers against observable markers only; an exhaustive leave-one-donor-out scatter with one donor beyond the gate; and a bootstrap histogram.

The panel’s observability is poor. Measured on the same scale the engine already applies to its background pool, 16 of the 44 markers fall below the 0.02 detection floor in astrocytes, including every cytokine in the panel (TNF 0.00006, IL6 0.00015, IL1B 0.00056) and the adhesion and vascular markers. Three more clear the floor in aggregate but in fewer than 60 of the 84 donors, which is the minimum a donor-level statistic requires: SOCS3, CCL2 and HMOX1. Four more sit at or below the ambient background, which we measured directly rather than assuming, by reading cell-type-exclusive markers inside astrocytes: the neuronal marker RBFOX3 is detected in 17.6% of astrocyte nuclei, the oligodendrocyte marker PLP1 in 14.5% and the microglial marker P2RY12 in 13.4%, which places C3 (11.5%), OCLN (9.4%), NEFL (7.3%) and ICAM1 (6.4%) outside interpretation. In total 23 of the 44 markers cannot be adjudicated (Figure 3b).

HMOX1 is the consequential case, because it carries the largest reported boundary effect in the panel. It is detected in 2.2% of astrocyte nuclei and clears the floor in 25 of 84 donors. Within the four donors of the first bin, one — H21.33.001 — has an HMOX1 detection rate of 24.3%, the highest in the cohort and about seventeen times the cohort median, while the other three are at 1.6%, 0.5% and 1.1%. That donor is not the substituted specimen discussed below, which is H21.33.037 and has an HMOX1 detection rate of 0.5%. The boundary effect for HMOX1 across this transition is −0.604 (Additional file 1), and the first bin’s value is set by that one donor rather than by the bin. By the audit’s own rule this is reported as not observable, and specifically not as evidence that HMOX1 is unchanged.

That spike is not explained by the covariates one would reach for first. Across all 84 donors, HMOX1 detection is uncorrelated with post-mortem interval (Spearman rho = -0.007), age at death (-0.046), brain pH (+0.078), RIN (+0.179), the ambient index (-0.047) and astrocyte yield (-0.005); none of the ten covariate tests survives Benjamini-Hochberg correction (smallest q = 0.297), and a regression of log detection on all of them together with CPS explains 6.5% of the variance, with no significant covariate. That statement is bounded by the cohort: at n = 84 the minimum rank correlation detectable at 80% power is 0.302, so a weaker confound would not be seen here. What the covariates cannot exclude, the pattern across genes argues against directly. A post-mortem or agonal stress artefact would be expected to move stress-response genes such as HMOX1 [15,16] and FKBP5 [17,18] together, and in the first bin they do not. On the nucleus-level z of the bin matrix, HMOX1 sits at +0.573 mean z in that bin while FKBP5 sits at -0.479 and BCL2 at -0.300 (Additional file 1). On the separate donor-level normalisation, where each gene is z-scored across the 84 donor means, the same split holds and the donor carrying the HMOX1 spike is itself below the cohort mean for both of the other two genes. The spike is a single-donor outlier that the available covariates do not account for - which is the configuration the benchmark plants deliberately, and the one the donor gate exists to catch.

A partial failure at G1 is a restriction rather than a disqualification, and here the restriction is uneventful. Rebuilding the bin matrix from only the 21 observable markers and rerunning the full engine returns the same first boundary, 0.2068 (Figure 3c). The boundary is not an artefact of including 23 markers that are close to noise.

It does, however, rest partly on one person. Exhaustive leave-one-donor-out moves the boundary by more than 0.05 CPS for one donor of 84, H20.33.012, which shifts it to 0.288 (Figure 3d); that donor sits at CPS 0.237 and contributes 1,108 astrocyte nuclei, a fifth of the second bin’s 5,492 and the second largest single contribution to it, behind 1,127 from another donor. By the gate as we defined it — no single donor may move the boundary by more than 0.05 CPS — the panel fails G4. We record that as a failure rather than round it off, because the failing configuration is the one the benchmark plants deliberately: a single high-yield donor dominating the bin adjacent to the boundary, which is the artefact class that passes all three previously published gates and is caught only here. The magnitude is not that of the planted artefact: the shift here is 0.081 CPS, against a median of 0.390 across the benchmark panels carrying that artefact and 0.003 across its real boundaries. The gate is a threshold and not a comparison, so that does not rescue the panel. What it records is that the panel lies between the two regimes the benchmark separates, and on the wrong side of the line we drew. A donor-level bootstrap gives a median of 0.207 with 86% of resamples within 0.05 CPS of it and a 95% interval from 0.196 to 0.491 (Figure 3e). Of the three questions most often asked of a finding of this kind, the boundary answers two: it is not driven by undetectable markers, and it is stable across the large majority of resamples. It does not answer the third.

### The boundary is not specific, and the reported p-value is a property of the null

The remaining question is whether the position is distinguishable from what the procedure returns on panels with no planted structure. We drew 1,000 random panels of 44 background genes, each gene matched to a panel marker in cohort-mean expression so that the random panels sit at the same expression level as the real one, and processed them identically.

Scored on the same statistic as the observation — the Ward first boundary — 753 of the 1,000 matched random panels fall within 0.05 CPS of 0.207. We report that fraction as a recurrence rate rather than as a p-value, because it is not a tail probability and it runs the other way from one: a high value means the position is not specific to the panel. The recurrence rate is 0.753, and the median of that null distribution is 0.207 itself. Restricting to the 21 observable markers does not rescue it: 705 of 1,000, a recurrence rate of 0.705 (Figure 3c). The boundary is where the procedure puts almost any panel.

This contradicts the value we reported, 0 of 1,000, and the contradiction is instructive rather than mysterious. Our deposited code builds the null from a different statistic than the one it tests. The observed value is taken as Hier_k3_bp1, the Ward first boundary; the null is accumulated as PCA_PC1, the piecewise breakpoint of the first principal component, under a comment that names it as the reported specificity statistic; and the reported p-value is the fraction of that PC1 null within 0.05 CPS of the Ward observation, which is a recurrence rate of the same construction as ours but scored across two different statistics. Our own synthetic benchmark did the same until we audited it for this manuscript: it stored only the PC1 null and compared the Ward primary against it. It now accumulates the Ward null alongside and scores the gate on that. The single-donor result is unchanged, and the published gates separate the other regimes more sharply than they did.

The two statistics have different null distributions on the same panels. The Ward null has median 0.207 and the PC1 null has median 0.450 (Figure 4a). Comparing the Ward observation against the PC1 null therefore reproduces the figure we reported exactly — 0 of 1,000, p < 0.001 — while the like-for-like comparison gives a recurrence rate of 0.753, and the PC1 observation against the PC1 null gives 0.244 (Figure 4b). That PC1 position, the late split near CPS 0.54 that the earlier analysis reported beside the primary one, is the third claim in Table 1. Scored like for like it recurs in 0.244 of random panels, and the two CUSUM components that supported it return identical values on this grid, so it fails G2 and G3 in turn. The value we reported is a calibrated test of nothing we observed: it is the position of a Ward boundary read against the null of a different component, and with the two null medians 0.243 CPS apart the value 0 of 1,000 is fixed by that construction rather than by the panel. We note also that the verdict string of the earlier analysis records a second figure, for a Ward null, that no script in the deposited repository computes: the token appears in two data files and in no code. We can confirm only what the deposited code does.

**Figure 4.**
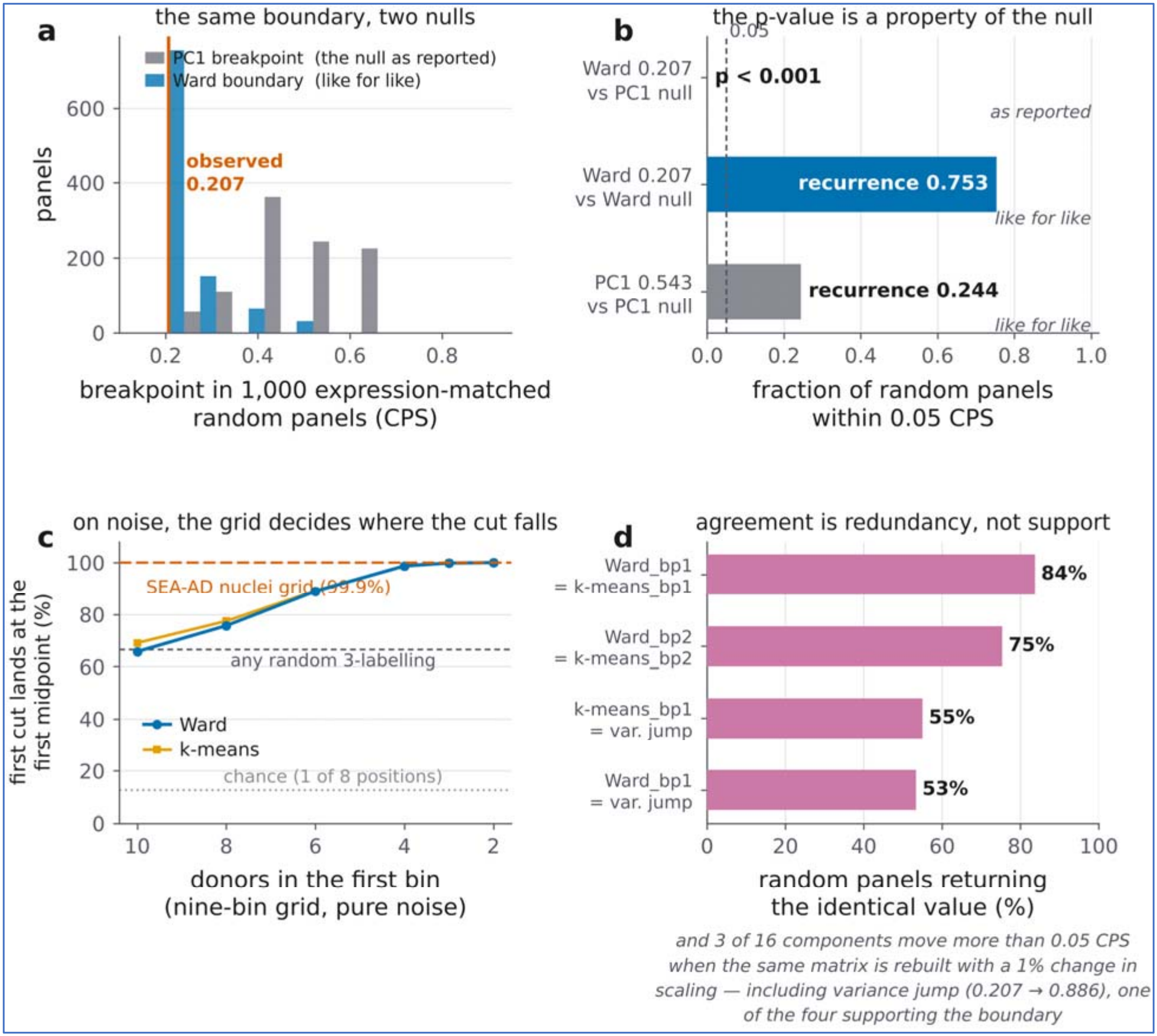
Why the boundary fails, and why four components agreed on it. (a) Breakpoints of 1,000 expression-matched random panels under the two statistics: the PC1 piecewise breakpoint, which is the null the earlier analysis used, and the Ward first boundary, which is the statistic the observation is scored on. The observed value is marked. (b) The same boundary tested three ways. (c) Pure-noise panels on nine-bin grids: the fraction in which the first cut lands at the first midpoint, as the first bin is made smaller, against the chance rate of one position in eight and against the rate for any random three-labelling of nine ordered points. The horizontal line is the rate on the cohort’s own nuclei-per-bin grid, which is parameterised by nuclei and not by donors and therefore has no position on this axis. (d) Pairs of components returning identical values across 300 matched random panels. **Alt text:** Four panels: overlaid histograms of two null distributions with the observed value marked; a bar chart of the same boundary tested three ways; a line chart of the first-midpoint rate as the first bin shrinks, with the real grid’s rate drawn as a horizontal reference line; and a bar chart of component pairs returning identical values.

No reanalysis was required to find this. The construction is four lines of our own deposited script, and the audit found it because G2 specifies that the null be scored on the observed statistic. That requirement is the entire content of the gate, and it is the one the original analysis did not state.

The same kind of mismatch appears a second time in the same engine, in a smaller form, and we report it rather than correcting it silently. One of the nineteen components is named Mahal_max_gap in the deposited code, is written out as Mahalanobis_maxgap for all eight cell types in one deposited table, and was described as a Mahalanobis maximum-gap in the earlier analysis. It is not one. The line computes the square root of the summed squared differences between consecutive bin rows, which is an ordinary Euclidean distance; a Mahalanobis distance requires an inverse covariance, and the repository contains no call to cov, solve or mahalanobis anywhere. The same line is duplicated across five analysis scripts and the name reaches six deposited tables, among them the consensus table deposited with the earlier analysis. The component is called the maximum Euclidean gap throughout this manuscript, which is what it computes. A statistic named for an operation it does not carry out is the same defect as a p-value scored against a null it does not match, and it is found the same way - by reading the deposited code rather than the text.

### Where the position comes from, and why four components agreed on it

A null distribution whose median coincides with the observation invites a structural explanation, and there is one. The engine reads a clustering boundary at the first position where the cluster label changes along the axis. On nine ordered bins, Ward and k-means partitions are almost never contiguous along that axis — 0.7% of draws on the cohort’s real grid — so the first label change is governed by the labelling rather than by any ordered structure. For a purely random assignment of three labels to nine ordered points the first change falls at the first midpoint two-thirds of the time.

Bin imbalance turns that tendency into a certainty. We generated pure-noise panels on nine-bin grids, scaling each bin’s noise by its size, and varied only the size of the first bin (Figure 4c). With ten donors in every bin, Ward’s first cut lands at the first midpoint in 66% of panels against a chance rate of 12.5%. At six donors it is 89%, at four 99%, at three 99.8%. On the cohort’s real nuclei-per-bin grid — 1,511 nuclei in the first bin against 17,019 in the eighth — it is 99.9%, and the smallest bin forms a singleton cluster in all but two of 40,000 draws. k-means behaves the same way, which is why the two methods agree.

That agreement was counted as support. It is not. Across 300 matched random panels, Ward and k-means return exactly the same first boundary in 83.7% of panels and the same second boundary in 75.3%; the variance-jump component matches each of them in about 54%. Eight of the 16 components take fewer than six distinct values across all 300 panels, and the 16 components return a median of 10 distinct values per panel (Figure 4d). Four components agreeing on nine bins is one finding reported four times.

The components are also fragile to choices that should not matter. Rebuilding the same bin matrix from the donor-level data under the same z-scoring convention reproduces it to a maximum absolute difference of 0.09 and a mean of 0.01; the mean is about a one percent change in column scaling, while the maximum is a much larger fraction of the single value it falls on. Under that perturbation three of the 16 components move by more than 0.05 CPS. One of them is the variance jump, which goes from 0.207 to 0.886, taking with it one of the four components that supported the primary boundary. A component that relocates across the axis under a one percent rescaling is not evidence about the axis.

The axis itself carries an uncertainty that the distributed data do not report. SEA-AD describes CPS as derived from quantitative neuropathology by a Bayesian model, so a posterior exists, but the released table gives point estimates only - no standard error, interval or draw. What is released instead is the same donors scored by independent fits: the Gabitto 2024 middle temporal gyrus score this paper uses [4], and the Travaglini 2026 multi-region scores [19], which give a global and a local CPS for the same region together with stain-specific Abeta and pTau components. Disagreement between independent fits of one quantity is a lower bound on its uncertainty, and here it is large relative to the grid. Gabitto and the Travaglini global score agree at Spearman 0.838, with a median absolute difference of 0.075 and a 95th percentile of 0.337; the global and local scores of the same study agree at 0.954 and still differ by a median of 0.128. A bin is 0.1 wide, so a typical donor moves about one bin between fits: 55 of 84 donors change bin between Gabitto and the global score and 72 of 84 between Gabitto and the local score.

Rebuilding the bin matrix from donor means under one fixed convention and changing only the axis moves the boundary, but not out of the position the grid prefers. The Gabitto axis returns 0.2068, reproducing the deposited value and confirming the reconstruction is comparable. The global axis returns 0.1861, the local axis 0.1780 and the Abeta component 0.1941 - all three at the first midpoint of their own grid, as the Gabitto value is of its - while the pTau component returns 0.3948. The consensus, computed on the reconstructed matrix these axes require rather than on the deposited one, is 5 of 16 on the Gabitto axis and 3, 2, 4 and 8 of 16 on the four alternatives. This is a second source of width on the same boundary, beside the donor bootstrap, and it is not reducible by sequencing more nuclei, because it is uncertainty about where donors sit on the axis rather than about what their cells express.

The alternative axes also show that a larger first bin is not by itself a safer grid. The first bin holds 4 donors on the Gabitto axis, 13 on the global axis and 18 on the local axis, and yet the same pure-noise simulation run on those grids, weighted by donors, places the first cut at the first midpoint in 95.0% and 98.7% of panels against 88.8% on the Gabitto grid. The controlled simulation above varies the first bin with every other bin fixed at ten donors; a real alternative axis redistributes the whole vector, and the Travaglini local grid buys a first bin of 18 at the cost of a second bin of 3 and an eighth bin of 1. What the grid forces is governed by the whole occupancy vector, not by the first bin alone, and no axis published for this cohort escapes it.

### The same audit on a threshold reported by others

A procedure that has only been run on its authors’ own finding has not been tested, and a procedure that rejects everything is useless. The SEA-AD authors report that pTau-bearing cells and Abeta plaques begin to accumulate more substantially, and cognitive deficits increase, in the CPS 0.4–0.6 window [4]. We put that claim through the same engine on the same nine-bin grid, using donor-level neuropathological staging as the input (Figure 5). One caveat applies to the whole of this section. CPS is itself derived from quantitative neuropathology, so the staging measures are not an independent external check on the axis; they are a partially circular one, and the comparison below asks only whether the same grid and the same engine put a different kind of input in a different place.

**Figure 5.**
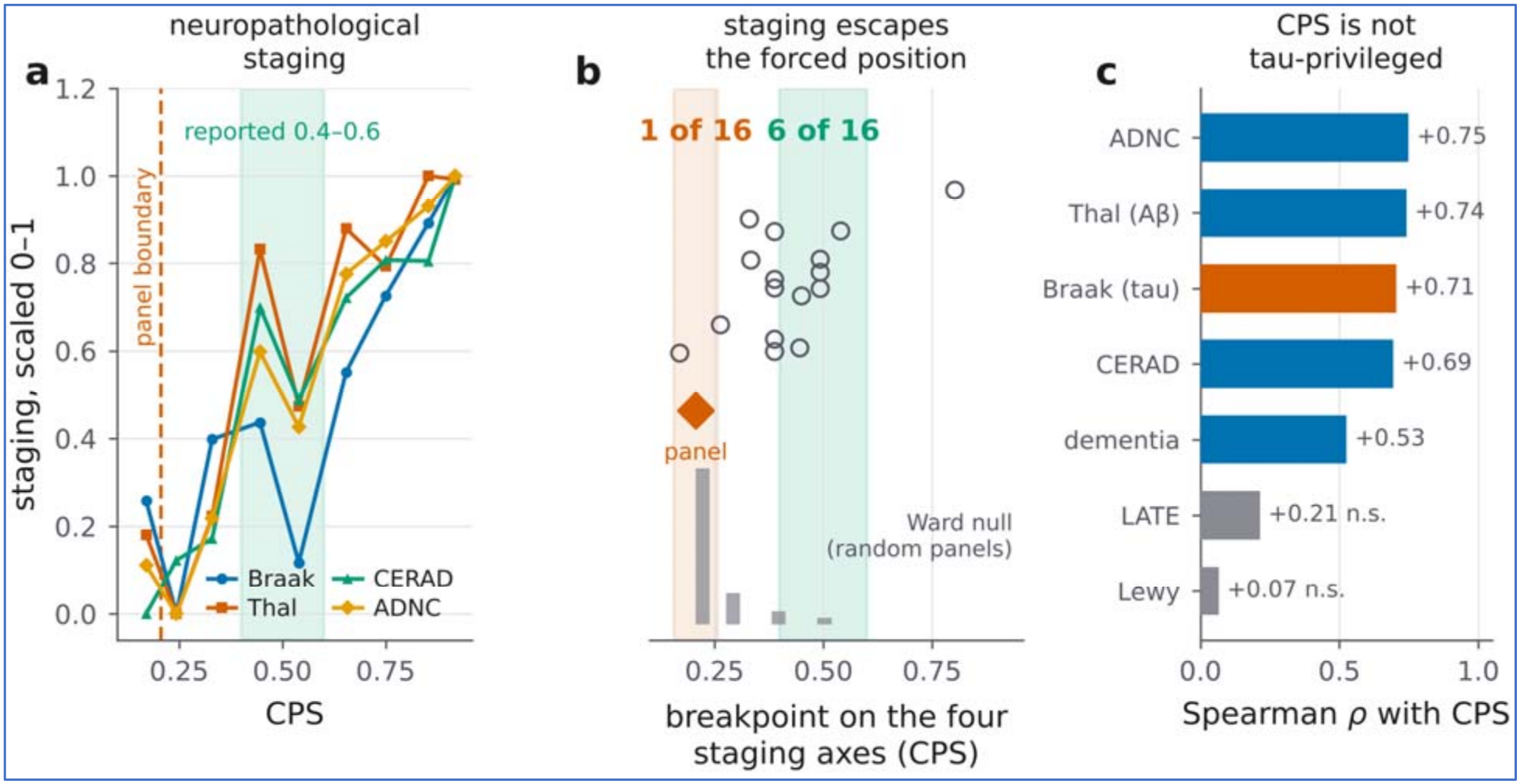
The same audit applied to a threshold reported by others. (a) Neuropathological staging along CPS, scaled to 0-1, with the window reported by the atlas authors shaded and the panel boundary marked. (b) Breakpoints of all 16 components on the four neuropathological axes — Braak, Thal, CERAD and overall AD neuropathologic change, on the panel’s own nucleus-weighted bin axis — over the Ward null from Figure 4a: 6 of 16 inside the reported window, 1 of 16 at the panel boundary, and the Ward first boundary at 0.388 against a null whose median is 0.207. (c) Rank correlation of each pathology axis with CPS; Braak stage is not more tightly bound to CPS than amyloid staging. CPS is derived from quantitative neuropathology, so these axes are not an independent external validation of it. **Alt text:** Three panels: staging measures plotted along CPS with the reported window shaded; the 16 component breakpoints on the staging axes plotted over the null distribution; and a bar chart of each pathology axis ranked by its correlation with CPS.

Braak, Thal and overall AD neuropathologic change each break at CPS 0.459 under piecewise regression and 0.498 under dynamic programming; CERAD breaks later, at 0.753 and 0.803; cognitive status breaks earlier, at 0.353 and 0.399. Figure 5a plots the four neuropathological axes; cognitive status is not among them. Those per-axis breakpoints are computed on the donor-mean CPS of each bin with unweighted donor averaging, since staging is a donor-level quantity. The joint run deliberately uses the other convention, because a like-for-like comparison requires it: running the full engine on the four neuropathological axes — Braak, Thal, CERAD and overall AD neuropathologic change — with the nucleus-weighted bin averaging and the nucleus-weighted bin-centre axis that the marker panel receives, so that the two analyses sit on an identical grid, places the Ward first boundary at 0.388 and 6 of 16 components inside the reported window (Figure 5b). Only 1 of 16 falls within 0.05 CPS of 0.207 — the position the same grid forces on noise. Tested against the like-for-like Ward null, the staging boundary gives a recurrence rate of 0.068: it is an order of magnitude below the 0.753 of the panel boundary, so it departs from the forced position; but it is above the 0.05 threshold, so it fails G2 as well and the audit does not certify it.

The contrast is the point. On the identical grid, with the identical engine and the identical null, staging data moves away from the position the grid prefers and the 44-marker panel does not. The audit distinguishes an input with ordered structure from one without, which is what the synthetic benchmark predicted and what a procedure that merely rejects everything could not do.

Because CPS is constructed from quantitative neuropathology that includes pTau immunoreactive density, any statement about the timing of tau events on this axis is partly circular, and the magnitude of that circularity can be bounded. Braak stage correlates with CPS at ρ = +0.705 (Figure 5c), which is weaker than Thal phase (+0.741) and weaker than overall AD neuropathologic change (+0.748). CPS is not privileged to tau; it is bound to AD pathology generally, and it is close to independent of co-pathology (LATE ρ = +0.214, p = 0.052; Lewy body stage ρ = +0.065, p = 0.554). Statements about when a tau-related event occurs on this axis remain circular; statements about transitions in AD pathology as a whole are less so.

## Discussion

Running this audit on our own detection produced a result we did not want. The boundary at CPS 0.207 is where the engine puts it and it survives the loss of the 23 markers the assay cannot see, but one donor of 84 moves it past our own donor gate, and that donor is a high-yield donor in the bin immediately above it, carrying a fifth of that bin’s nuclei — the mirror of the configuration the benchmark plants, which shifts a high-yield donor in the bin immediately below the step. It is also where that engine puts three-quarters of matched random panels, and where it puts pure noise on this grid in 99.9% of draws. The specificity claim we reported rested on a null built from a different statistic than the one being tested, and the four-component consensus that supported it is one method counted four times, one of which relocates across the axis under a one percent change in scaling.

The general lesson is narrow and checkable. A permutation p-value is a statement about a particular statistic, and scoring the observation against the null of a different statistic yields a number that looks like evidence and is not. The failure is easy to make: a pipeline that computes nineteen quantities and stores one of them for the null will produce it silently, and no amount of resampling will reveal it, because the arithmetic is correct at every step. The only protection is to state which statistic the null is built from and to check that it is the observed one.

The second lesson concerns what a clustering method means on an ordered axis. Ward and k-means do not know that the bins are ordered. Their partitions are almost never contiguous along the axis, so the common convention of reading a boundary at the first label change is not reading a transition at all; it is reading where the smallest and noisiest row happened to separate. On a balanced nine-bin grid this convention alone places the boundary at the first midpoint two-thirds of the time, and on the cohort’s own unbalanced grid it does so in 99.9% of draws. Any analysis that bins donors and then clusters the bin means inherits this, whatever the biology.

Four limitations bound what this study can claim. With a single cohort the region and cohort gate cannot be exercised, so no boundary examined here reaches a verdict of generalizable — including the atlas authors’ window, which this audit does not certify either. The axis is also uncertain in a way the released data do not quantify, and the bound given here - the spread between independent published fits - is a lower one. Two covariates that bear directly on the axis, agonal state and sequencing batch, are not released with the SEA-AD donor metadata, so the covariate test reported here is incomplete by exactly those two terms. And the benchmark is calibrated on artefact classes we chose, on the published benchmark grid of twenty equal bins holding six donors each; a seventh artefact we did not think of would pass, and the benchmark is where that would have to be demonstrated. That grid is balanced where the cohort’s is not, so we ran the same benchmark again on the cohort’s own nine bins of 3 to 19 donors, changing the grid and nothing else. The audit still certifies the planted boundary in 16 of 16 replicates there, so it is not vacuous on the grid it actually analyses. The single-donor artefact behaves differently: on the cohort’s grid it fails support as well as leave-one-donor-out, where on the published grid it clears all three published gates and only the donor gate catches it. The finding that the published gates miss this artefact is therefore a finding about the balanced grid those gates were published on. Two shapes are visible from here and are not covered. The first is a choice made upstream of every component, such as a preprocessing or scaling convention that all of them inherit: the independence gate tests what the components return and not what they share before they run, and one component here relocates across the axis under a one per cent change in scaling, so the benchmark should be extended to preprocessing choices and not only to panel construction. The second is a technical gradient carried at the level of the donor, such as agonal state or sequencing batch, that tracks disease stage and acts on the gene class a panel is drawn from; a reactive-astrocyte panel is an unfavourable case, because stress-response genes respond to agonal and post-mortem conditions, and an artefact of that shape is distributed across donors, so leave-one-donor-out is not the instrument that would find it. That second shape also bears on the region and cohort gate: recovery in a second region of the same donors and recovery in an independent cohort are not equivalent evidence, because a confound carried at the level of the donor recovers in both regions of that donor, and where the gate can be exercised an independent cohort is the stronger test. What the benchmark does establish is that the audit is not vacuous: it certifies planted boundaries in every replicate and rejects five artefact classes, and on real data it separates staging input from marker-panel input on the identical grid.

## Conclusions

Three recommendations follow for analyses that report a transition on a pseudo-progression axis. Build the null from the statistic that will be reported, and say so. Report the number of donors in each bin, not only the number of nuclei; a bin of four donors and a bin of nineteen are not comparable quantities, and the imbalance is what determines where a clustering boundary lands. Test components for mutual redundancy before counting them as consensus [20], because the number of positions a short binned axis can express is small enough that unrelated methods agree by construction.

The audit does not adjudicate between a continuous and a punctuated account of astrocyte change. It tests a detection and not a process, and the pipeline it audits already favours the appearance of a step, so a boundary that survives it is weak evidence for punctuation and a boundary that fails it is no evidence for continuity. None of this is specific to Alzheimer’s disease, to astrocytes, or to this axis. It is specific to the situation in which donors are ordered along an estimated coordinate, binned, summarized, and then handed to a detector — which is now the common situation.

## Methods

### Data

All analyses use the SEA-AD [4] MTG snRNA-seq object (SEAAD_MTG_RNAseq_final-nuclei.2024-02-13.h5ad; 1,378,211 nuclei). Of 89 donors, 84 carry a defined continuous pseudo-progression score (CPS) and only these enter any analysis. Astrocyte analyses use 67,419 nuclei. CPS is a donor-level coordinate; every donor was verified to carry exactly one CPS value before donors were used as the unit of resampling. Donors are binned on the nine-bin grid of the earlier analysis, with cut points at 0.2 through 0.9; no nucleus has a CPS below 0.1, so the first bin is the interval below 0.2 and holds 4 donors and 1,511 nuclei. The nine bins hold 4, 9, 10, 3, 6, 9, 17, 19 and 7 donors and 1,511 to 17,019 nuclei. CPS is not uniform on the unit interval (Kolmogorov-Smirnov D = 0.238, p = 1.2 x 10^-4). Two specimens in this object are affected by a metadata correction published on the Sage Bionetworks AD Knowledge Portal on 25 June 2026, which exchanges the donor and tissue assignments of M2TX_210727_207_E01 and M1TX_210723_159_G01; the nuclei labelled donor H21.33.037 and tissue MTG in the release used here are in fact the DFC tissue of donor H20.33.016, whose own CPS is 0.6165. This object carries the pre-correction mapping. Because CPS is a donor-level property the correction does not move H21.33.037 between bins and the first bin still holds four donors; what changes is which specimen supplies its contribution to that bin. That donor contributes 415 of the first bin’s 1,511 astrocyte nuclei, and removing it is one of the 84 leave-one-donor-out runs reported at G4: the Ward first boundary moves from 0.2068 to 0.2049. A sensitivity analysis over every bin profile the substituted specimen could carry, and over the full admissible range of its share of the bin, moves the boundary by at most 0.010 CPS on the panel audited here, and in the direction the correction implies — removal of a late-trajectory sample from the lowest bin — it moves the first bin further from the remaining bins, which reinforces rather than weakens the grid-bias result of Figure 4c (Additional files 2 and 3). A third corrected MTG specimen in the same change log, M2AT_220121_206_D01, is an ATAC library and cannot enter an RNA-seq analysis; the donor label it carried before correction belongs to the Reference series, which has no CPS and is excluded here. The Allen Institute re-released the middle temporal gyrus on 22 June 2026 as part of the multiregion dataset, and that release carries the corrected donor assignments. It is not the object audited here, and deliberately so. The same release also maps every nucleus onto an expanded taxonomy, under which a small number of MTG nuclei change cell type; flags and removes nuclei that the earlier quality control passed; and recomputes the latent space and embedding over all ten regions. A boundary recomputed on it would move for four reasons at once, and the claim under audit was made on the earlier release, so auditing it requires that release. Additional files 2 and 3 isolate the donor correction on its own, which is the question the audit has to answer.

### Observed panel and bin matrix

The panel is fixed and predates this audit: it is the 44-marker reactive-astrocyte panel of the analysis the audit examines, and it is not modified anywhere in this study. It was assembled from seven areas of astrocyte biology - reactive identity [12,13,21–23] (GFAP, SERPINA3, VIM, FBLN5, AQP4, MERTK, MFGE8, SOX9, FKBP5), inflammatory signalling [24] (C3, STAT1, STAT3, SOCS3, NFKB1, IL1B, IL6, TNF, CCL2, CXCL12, CXCL16), the adhesion and vascular interface (ICAM1, VCAM1, VWF, SELE, OCLN, PECAM1), AD genetic risk [25–27] (APOE, CLU, TREM2, CR1, CD33), iron handling and oxidative stress [15,16,28,29] (FTH1, FTL, HMOX1, NFE2L2, TFRC), neurotrophic support and neuronal injury (NEFL, BDNF, GDNF, NGF), and cell death (APP, CASP3, BCL2, TP53). Four markers carried by our earlier work [30,31] - PTGDS, LCN2, MAPT and SLC16A3 - were deliberately excluded so that the boundary would be detected independently of them, PTGDS entering only as an externally validated positive control [30].

Several panel markers are not astrocyte-specific. That is deliberate rather than an oversight: the panel targets processes astrocytes take part in, including the vascular interface and microglia-astrocyte signalling, and whether those processes are measurable inside astrocyte nuclei is an empirical question rather than a design assumption. G1 answers it, and answers it against the panel: of the six adhesion and vascular markers, OCLN and ICAM1 fall at or below the directly measured ambient band, as do C3 and the neuronal marker NEFL. The audit does not assume the panel was well chosen; it measures which of its markers can be adjudicated at all. Whether a larger or differently constituted panel would return a different boundary is a separate question, and it is answered by the 1,000 expression-matched random panels of G2 rather than by the composition of this one.

The observed 9 x 44 bin matrix is taken verbatim from the deposited repository (data/SEAAD_44panel_bin_means.csv), with the axis given by its nucleus-weighted mean CPS per bin. Using the deposited matrix rather than a reconstruction removes every preprocessing choice from the observed side of the comparison.

Where a matrix had to be built for genes outside the panel — the background pool, and the restriction to observable markers — the repository’s own convention was followed: each gene is z-scored across all astrocyte nuclei, then averaged within bins. The per-gene mean and standard deviation across nuclei were reconstructed exactly from per-(donor x gene) sums of x and x^2 and the per-donor nucleus counts. This reconstruction reproduces the deposited panel matrix to a maximum absolute difference of 0.092 and a mean of 0.012; the residual difference is used in the fragility analysis and is not otherwise relied on.

### Boundary-detection engine

The nine algorithms are applied to the bin matrix with axis values equal to nucleus-weighted mean CPS per bin: (1) piecewise linear regression on each of PC1-PC3, exhaustive search over 50 candidate breakpoints, minimizing summed residual sum of squares; (2) CUSUM on each of PC1-PC3; (3) maximum Euclidean gap between consecutive bin rows, reported at the midpoint, which is the component the deposited code names Mahal_max_gap and one deposited table writes out as Mahalanobis_maxgap (see Results); (4) Ward.D2 hierarchical clustering [32,33] cut at k = 3, boundaries at midpoints between adjacent bins with differing labels, first and second reported; (5) k-means at k = 3 with ten restarts, boundaries as for (4); (6) optimal single change-point by dynamic programming on each of PC1-PC3 with a minimum segment length of two bins; (7) variance jump, the adjacent bin pair maximizing the absolute difference in across-marker variance; (8) trajectory inflection, the axis value maximizing the absolute second difference of Euclidean distance from the first bin; (9) segmented regression [34] on each of PC1-PC3. Principal components are computed with centring and without scaling. All components are invariant to the sign of the principal component. Components (9) depend on the segmented-regression implementation and are excluded from every analysis reported here; the remaining 16 reproduce the deposited values exactly.

### The five gates

#### G1 observability

A marker is observable if its detection rate in the cell type analysed is at least 0.02 - the floor the engine already applies to background genes - if it clears that floor in at least 60 of the 84 donors, a threshold set so that a marker absent from a quarter of the cohort cannot carry a bin mean, and if its detection rate exceeds the upper bound of the directly measured ambient band. No marker’s verdict in this panel turns on the exact cut, as the separation in Figure 3b shows. The three criteria are applied in that order, so a marker too few donors carry is reported as such even when it also sits inside the band. The band is the nucleus-weighted detection of the ambient markers, on the same scale as every other detection rate reported here, and its upper bound, 0.176, is the value the verdict uses. The ambient band is estimated as the detection of cell-type-exclusive markers inside the cell type analysed. A marker-level claim that fails G1 exits as not observable. A panel-level claim is instead restricted to its observable markers and the boundary recomputed; it fails G1 only if the recomputed boundary differs by more than 0.05 CPS or fewer than ten markers remain.

#### G2 specificity

The statistic is the recurrence rate: the fraction of 1,000 expression-matched random panels of the same size, drawn from background genes, whose boundary falls within 0.05 CPS of the observed one. We do not call it a p-value. It is not a tail probability, and it runs in the opposite direction from one, in that a high value is a failure rather than a pass; a panel fails G2 when the recurrence rate exceeds 0.05. The null must be accumulated from the same component that supplies the observed value. The quantity reported for this boundary as p < 0.001 is of the same construction, which is what makes the two directly comparable; the defect in it is the mismatch of statistics, not the form of the statistic. Expression matching draws, for each panel marker, one background gene from the 50 nearest in log cohort-mean expression, without replacement within a panel.

#### G3 independence

Three quantities are computed on 300 expression-matched random panels and they are not interchangeable, so the gate names the one that decides it. First, components are tested pairwise for identical returns: seven of the 120 pairs return the same value in more than 40% of panels, and collapsing those pairs into connected groups leaves 10 groups among the 16 components. Second, components taking fewer than six distinct values across the 300 panels are reported as near-constant; eight do. Third, and this is the quantity the gate uses and the one reported as the effective count, the number of distinct values the 16 components return within a single panel, whose median across the 300 panels is 10. That median is a property of the engine on this grid and not of any one claim, so G3 does not separate claims: with 10 effective values among 16 components, every consensus count computed on this engine is narrower than its component count implies. We therefore report the effective count rather than a pass, and record G3 as failed wherever a verdict rests on a consensus count.

#### G4 donor stability

Exhaustive leave-one-donor-out, requiring that no single donor moves the boundary by more than 0.05 CPS, together with a 1,000-sample donor bootstrap. The leave-one-donor-out criterion alone decides the gate: one donor exceeding the tolerance fails it, and no fraction of the cohort is admitted as a permissible exception. The bootstrap interval is a percentile range of the resampled boundaries, not a confidence interval, and is called that throughout. It is reported for interpretation and carries no threshold of its own, because with 84 donors on nine bins a resampled cohort can leave a bin sparse or empty, so the interval mixes boundary instability with bin occupancy and is not a test of either.

#### G5 region or cohort

Recovery in a second region or cohort in which cell-type composition permits the same question. Not exercisable in this study.

### Donor covariates

Donor-level covariates were tested against HMOX1 detection in astrocytes for all 84 donors. Continuous covariates are post-mortem interval, brain pH, RIN, the ambient index, astrocyte yield and CPS, tested by Spearman correlation; binary covariates are sex, APOE e4 carriage and the SEA-AD severely-affected flag, tested by Mann-Whitney. SEA-AD reports age at death as "90+" for 46 of the 84 donors, so age is not continuous here: it enters the rank correlation as a single tied group above every numeric age and the regression as the indicator age >= 90. The ten tests are corrected together by Benjamini-Hochberg. No donor has a zero detection rate for any marker entering a log model here, the smallest value being 0.0022, so no zero handling arises. The multivariable model is ordinary least squares on log10 detection with all covariates and CPS. Because a null result is reported, the minimum detectable effect is given with it: at n = 84 and 80% power the smallest detectable rank correlation is 0.302 and the smallest detectable standardised difference is 0.63 to 0.91 depending on group sizes. Two covariates that bear on the axis, agonal state and sequencing batch, are not released in the SEA-AD donor metadata and could not be tested. Gene-level comparisons across the first bin use donor-mean expression z-scored across the 84 donors, which is a different normalisation from the nucleus-level z used for the bin matrix and is reported only for direction.

### Ambient index

The ambient index for a donor is the mean detection, within astrocytes, of three markers exclusive to other lineages: P2RY12 (microglia), PLP1 (oligodendrocytes) and RBFOX3 (neurons). The ambient band used at G1 is the range spanned by those three markers’ cohort-level detection rates, 0.134 to 0.176.

### CPS uncertainty

SEA-AD distributes CPS as a point estimate per donor with no posterior summary, so the uncertainty of the axis is bounded here from independent fits of the same donors rather than from a released posterior. Two published sources supply scores for these donors and are used here: Gabitto 2024 [4] (middle temporal gyrus, one score per donor; the axis used throughout this paper and, as of June 2026, the score shown on the SEA-AD web resources) and Travaglini 2026 [19] (multi-region, global and local scores with Abeta and pTau components; the middle temporal gyrus rows are used). A third recent fit, Kana 2026 [35], is reported for the caudate nucleus and therefore supplies no score for the middle temporal gyrus donors analysed here; it is cited for context and is not used in the axis-swap analysis. Agreement is reported as Spearman correlation and as the distribution of absolute differences. For the axis-swap analysis the bin matrix is rebuilt from the donor-level table under a single convention - each panel marker z-scored across the 84 donor means, then averaged within bins weighted by astrocyte count - so that the only quantity differing between axes is the CPS value. That reconstruction returns 0.2068 on the Gabitto axis, matching the deposited bin matrix, which is what makes the comparison across axes interpretable. The local axis leaves the ninth bin empty and is therefore run on eight bins. Grid-bias percentages quoted for the alternative axes are donor-weighted, because nuclei counts are not available outside the middle temporal gyrus; the donor-weighted figure for the Gabitto grid is given alongside them for comparison with the nucleus-weighted figure reported in Results.

### Grid-bias simulation

Pure-noise panels of 44 markers were generated on nine-bin grids, each bin’s noise scaled as the inverse square root of its size, with no planted structure of any kind. Forty thousand panels were drawn per configuration, which holds the 95% interval of every rate below half a percentage point. Recorded per panel: whether Ward’s first label change falls at the first midpoint, the same for k-means, whether the three clusters are contiguous along the axis, and whether any cluster is a singleton. Configurations: balanced grids of 5, 9, 15, 20 and 30 bins with ten donors each; nine-bin grids with the first bin set to 10, 8, 6, 4, 3 and 2 donors and the rest at ten; and the cohort’s real nuclei-per-bin vector. The random-labelling baseline is the fraction of 40,000 uniform assignments of three labels to nine ordered points whose first label change falls at the first position.

### Synthetic benchmark

A synthetic cohort of 120 donors is placed on a 20-bin grid, six donors per bin, with per-donor nucleus counts resampled from the real astrocyte yields. Background genes are 30% flat noise and 70% late logistic transitions, which reproduces the empirical random-panel null shape. Panels of 44 markers are drawn from a 1,500-gene background. Regimes: real (a co-regulated step at CPS 0.30 added to 0.6 x background), global offset (the same step added to every background gene before sampling), null (background only), ramp (a monotone term in CPS), single-marker decoy (one marker given a step five times the panel effect), and single-donor artefact (the highest-yield donor in the bin below the step shifted on every marker). Support is the number of branch-independent components whose boundary falls within 0.05 CPS of the primary, so it counts how many components agree with the Ward first boundary on the same panel. On this 20-bin grid the k-means component is not computed: the exhaustive global optimum the engine uses is feasible only on the nine-bin grids of the real-data analyses, so support here is out of 14 components rather than the 16 available there, and the random-panel null and the planted panels lose the same two, which keeps the gate like for like. Gates are fixed a priori: support at or above the 95th percentile of random-panel support, specificity a recurrence rate of at most 0.05 against 200 random panels, scored on the same component that supplies the observation, and leave-one-marker-out and leave-one-donor-out shifts of at most 0.05 CPS. Sixteen replicate panels per regime, each an independent draw of 44 markers from the 1,500-gene background rather than a repetition of one panel. Sixteen separates the regimes reported here, which differ by 16 of 16 panels, and is not enough to estimate a rate finely; no proportion from the benchmark is quoted to a finer resolution than that.

### Neuropathological staging axes

Braak stage [36], Thal phase, CERAD score, overall AD neuropathologic change and cognitive status are ordinal donor-level variables and are coded in clinical order. Two axis conventions appear in this analysis and are distinguished throughout, because they are not interchangeable. Per-axis breakpoints use the donor-mean CPS of each bin with unweighted donor averaging, which is the natural treatment of a donor-level variable: on that axis Braak, Thal and overall AD neuropathologic change break at 0.459 under piecewise regression and 0.498 under dynamic programming, CERAD at 0.753 and 0.803, and cognitive status at 0.353 and 0.399. Piecewise regression and the dynamic-programming changepoint are invariant to affine rescaling of the response, so the unit scaling used for display in Figure 5a does not move these positions. Because the four axes are ordinal and carry different ranges - Braak 0-6, Thal 0-5, CERAD and overall change 0-3 - the joint run was repeated under six codings: the clinical order as used, each axis rescaled to the unit interval, each axis z-scored across bins, and the clinical order squared, square-rooted and replaced by ranks. The Ward first boundary is 0.3880 under all six; only the count inside the reported window moves, between four and seven of 16. The reported position is therefore not an artefact of equal spacing or of the unequal ranges. The joint run itself uses the four neuropathological axes — Braak, Thal, CERAD and overall AD neuropathologic change — on the astrocyte nucleus-weighted bin axis with nucleus-weighted bin averaging, which is exactly what the 44-marker panel receives, because the purpose of that run is a like-for-like comparison on an identical grid; on that axis the Ward first boundary is 0.388, 6 of 16 components fall inside the reported window and 1 of 16 falls within 0.05 CPS of the panel boundary. Cognitive status is reported per axis and in Figure 5c but is not part of the joint run, which is restricted to neuropathological measures. One donor carries the value “Unclassifiable” for LATE stage and is excluded from that correlation only (n = 83).

### Statistics and reproducibility

Correlations are Spearman unless stated. Multiple comparisons use Benjamini-Hochberg [37]. All random procedures use seed 42. The engine’s k-means is not one of them: the earlier study’s R implementation used ten restarts under that seed, and the engine computes the exhaustive global optimum instead, which ten Hartigan-Wong restarts reach on a nine-bin grid at k = 3, so that component is reproduced without depending on R’s generator.

### Availability of data and materials

Project name: AD-Boundary-Audit.

Project home page: https://github.com/YoungOukKim/AD-Boundary-Audit.

Archived version: v2.4.1 (commit d3014da), archived at Zenodo, doi:10.5281/zenodo.25544552. Operating system(s): platform independent; developed and run on Linux.

Programming language: Python 3.13.18 and R 4.3.

Other requirements: numpy 2.5.3, scipy 1.18.1, pandas 3.0.5, scikit-learn 1.9.1, matplotlib 3.11.2 and openpyxl 3.1 for the Python pipeline; the R engine additionally requires the segmented package, whose components are excluded from every analysis reported here for that reason.

License: MIT for the code; the derived data files the deposit ships are CC BY 4.0.

Each table in the deposited data directory is written by exactly one script, and run_all.py regenerates every table and every figure in the one order in which the scripts may be run. Stating that constraint is not the same as enforcing it, and the gap between the two is the same class of defect this paper reports: a one-to-one map asserted in prose can drift from the code with nothing registering it. run_all.py --verify is the enforcement: it derives the table-to-script map from the code itself, regenerates every table and every figure, and requires the result to be byte-identical to what is deposited. The deposit archived here was passed through it.

### Data set and accession

The data set supporting the results of this article is the public nuclei-by-gene AnnData object released by the Seattle Alzheimer’s Disease Brain Cell Atlas [4], specifically the middle temporal gyrus object SEAAD_MTG_RNAseq_final-nuclei.2024-02-13.h5ad, distributed through the AWS Open Data Registry bucket sea-ad-single-cell-profiling. That release was superseded on 22 June 2026 by a re-release of the middle temporal gyrus within the multiregion dataset; the object used here now sits under MTG/RNAseq/previous_objects/ in the same bucket, and the path is given because the top-level listing carries only the 2026-06-22 objects. The controlled-access sequencing data for the same cohort are held separately at Sage Bionetworks under accession syn26223298 and were not used here. The donor-level and bin-level tables derived from it, which regenerate every figure and every number reported here, are deposited with the source code above. No new data were generated by this study.

### Additional files

Additional file 1. SuppTable_S1_drivers.csv (CSV). Supplementary Table S1 — nucleus-level z of the panel markers by bin. Forty-four rows, one per panel marker, giving its change in mean z across the boundary and its mean z in the bins either side of it; HMOX1 is identified as the leading driver from this table.

Additional file 2. SuppTable_S2_correction_sensitivity.csv (CSV). Supplementary Table S2 — sensitivity of the boundary consensus to the SEA-AD specimen-metadata correction of 25 June 2026. Eight rows, one per panel and weighting scenario: the 44-marker panel audited here, the marker panel of the earlier analysis, and astrocyte- and microglia-restricted panels, each under the measured bin-1 share of the substituted specimen and under the largest share the released counts permit. Each row gives the previously reported and corrected primary Ward boundary and the shift between them, the sixteen-component consensus before and after, the minimum breaking radius, and the donor deviation that would be required to change the verdict. The two consensus columns hold text ratios of the form 4/16, which spreadsheet software will read as dates; import the file as text, or read it with the deposited code.

Additional file 3. SuppTable_S2_correction_sensitivity_readme.txt (plain text). Column key and provenance for Additional file 2: how each column is computed, the committed reference outputs against which the engine that produced it was verified, and why the segmented-regression components are excluded.

## Supporting information

Additional file 1. Supplementary Table S1 - nucleus-level z of the panel markers by bin

Additional file 2. Supplementary Table S2 - sensitivity of the boundary consensus to the SEA-AD specimen-metadata correction

Additional file 3. Column key and provenance for Additional file 2

## List of abbreviations

AD: Alzheimer’s disease
ADNC: overall Alzheimer’s disease neuropathologic change
APOE: apolipoprotein E
ATAC: assay for transposase-accessible chromatin
BH: Benjamini-Hochberg
CERAD: Consortium to Establish a Registry for Alzheimer’s Disease
CPS: continuous pseudo-progression score
CUSUM: cumulative sum
DFC: dorsolateral prefrontal cortex
DP: dynamic programming
LATE: limbic-predominant age-related TDP-43 encephalopathy
MTG: middle temporal gyrus
OLS: ordinary least squares
PC: principal component
PCA: principal component analysis
PMI: post-mortem interval
RIN: RNA integrity number
SEA-AD: Seattle Alzheimer’s Disease Brain Cell Atlas
snRNA-seq: single-nucleus RNA sequencing.

## Declarations

### Ethics approval and consent to participate

Not applicable

This study is a reanalysis of de-identified human post-mortem data released by the Seattle Alzheimer’s Disease Brain Cell Atlas under its own consent and governance framework. No new human or animal data were collected.

### Consent for publication

Not applicable.

### Authors’ contributions

Y.K. designed the audit, wrote the boundary-detection engine and the synthetic benchmark, performed the reanalysis and wrote the manuscript. W.H. and S.J.P. contributed to the design of the gate criteria and to the interpretation of the detection-limit and donor stability results. Y.C.K. validated the Python transcription of the engine against the deposited component values. Y.E.C. assembled and checked the neuropathological staging and donor covariate tables. Y.K., W.H. and S.J.P. contributed equally. All authors read and approved the final manuscript.

## Acknowledgements

We thank the Allen Institute for Brain Science and the SEA-AD consortium for releasing the atlas, the donor metadata and the neuropathological staging that made this audit possible.

## Disclosure of use of AI-assisted tools including generative AI

Claude (Anthropic, Opus 5) was used as an assistant: to transcribe the R boundary-detection engine into Python, to write and run the analysis and figure scripts, and to draft and revise manuscript text. The authors directed and reviewed all output. Every number reported here was recomputed from the deposited data by the deposited code and checked against it, and the authors take full responsibility for the content of this article. The tool is not an author.

