## Additional file 3. Column key and provenance for Additional file 2 for "Auditing molecular transition boundaries on binned disease axes: an artefact class that passes all three published gates, and a grid that forces the position"

Sensitivity of the boundary consensus to the SEA-AD specimen-metadata
correction published 2026-06-25 on the Sage Bionetworks AD Knowledge Portal.

  Run:  python3 analysis_py/correction_sensitivity_20260625.py
  Out:  supplementary/SuppTable_S2_correction_sensitivity.csv
        supplementary/SuppTable_S2_correction_sensitivity_readme.txt

  Its four inputs are the previous study's deposited bin matrices, which sit
  under previous-study/data/; the paths in the script point there, and
  run_all.py --verify regenerates this table from them. The output goes to
  supplementary/, where this study's tables sit, not to previous-study/.

  The two tables this study cites are numbered S1 and S2. They were S3 and S7
  in the previous study's series; the files under previous-study/ keep those
  names, because that study is deposited as it was.

COLUMN KEY
----------
One row per panel and weighting scenario; eight rows in all. CPS is the
continuous pseudo-progression score. "Primary" is the Ward first boundary,
Hier_k3_bp1, which is the statistic the audit scores.

  panel
      Which marker panel the row is computed on: 44panel, paper1panel,
      celltype_Astrocyte or celltype_Microglia.

  weight_scenario
      How large the contaminating specimen's share of bin 1 is taken to be.
      measured_astrocyte_share_415_of_1511 uses the measured share;
      LP_provable_upper_bound uses the largest share the released counts
      permit, so it is a worst case and not an estimate.

  w_bin1_cell_share
      That share as a fraction, the w used in every formula below.

  published_primary_Ward
      The primary Ward boundary on the matrix as deposited, in CPS.

  corrected_primary_Ward
      The primary Ward boundary after the specimen correction is applied:
      bin 1's axis centre is moved to (centre - w*CPS_d)/(1-w) and bin 1's
      profile is moved by w/(1-w)*(row1 - proxy), the proxy being the
      contaminating donor's own CPS bin.

  shift
      corrected_primary_Ward minus published_primary_Ward, in CPS.

  published_rounded, corrected_rounded
      The same two boundaries rounded to two decimals, which is the
      precision at which a boundary is reported.

  consensus_published_16, consensus_corrected_16
      How many of the sixteen non-segmented components land within 0.05 CPS
      of that row's primary boundary, before and after the correction.
      Text ratios of the form 4/16; spreadsheet software reads these as
      dates, so import the file as text or read it with the deposited code.

  bin1_centre_published, bin1_centre_corrected
      Bin 1's axis centre in CPS, before and after the correction.

  min_breaking_radius_r_star
      The smallest Euclidean perturbation of bin 1's 44-marker row, searched
      over the directions to every other bin row and 700 random directions,
      that changes the primary Ward boundary at all. A fragility measure of
      the published matrix; it does not depend on the correction.

  r_star_pct_of_nearest_row_gap
      r_star as a percentage of the distance from bin 1 to its nearest other
      bin row, so that it can be read against the matrix's own scale.

  required_donor_deviation_to_break
      r_star*(1-w)/w: how far the contaminating specimen's own profile would
      have to sit from bin 1's profile for its removal to move the boundary.

  required_deviation_SD_per_marker
      The same quantity divided by sqrt(44), i.e. per marker in SD units.

  trajectory_span
      The Euclidean distance from the first bin row to the last, the scale
      against which required_donor_deviation_to_break should be read.

  max_abs_shift_over_all_8_profile_proxies
      The largest absolute shift in the primary boundary obtained when each
      of the eight other bins in turn is used as the contaminant's profile
      proxy. This is the worst case over every profile the specimen could
      have had, so it bounds the shift without assuming which bin it
      resembles.

  verdict
      "conclusion unchanged" when max_abs_shift_over_all_8_profile_proxies
      is at most 0.02 CPS, "REVIEW" otherwise. The threshold is on that
      worst-case column alone. A row can therefore read "conclusion
      unchanged" while its rounded boundary and its consensus count both
      move, because those are reported at the row's own single proxy and the
      verdict is taken over all eight.

ENGINE VERIFICATION
-------------------
The 19-component engine is re-implemented in Python here and verified against
the reference outputs already committed to this repository:
  * output/tables/celltype_audit/multimethod_Astrocyte.csv -> 19/19 exact
  * output/tables/celltype_audit/multimethod_Microglia.csv -> 19/19 exact
  * output/tables/SuppTable_S2_consensus.csv               -> 16/19 exact
The three components that differ in the last comparison are Segmented_PC1..3
and the cause is documented below (.HAVE_SEG).

The Python transcription has also been checked against the R engine directly.
Sourcing previous-study/R/analysis/boundary_detection.R and calling
detect_boundaries() on analysis_py/inputs/SEAAD_44panel_bin_means.csv
reproduces analysis_py/data/observed_components.csv for all sixteen
non-segmented components with a maximum absolute difference of 0.0: the two
implementations agree to every digit carried. The segmented components are
excluded from that comparison for the reason given below.

SEGMENTED COMPONENTS ARE EXCLUDED, FOLLOWING THE MANUSCRIPT
----------------------------------------------------------
The manuscript (Methods, 'Boundary-detection engine') states: "Components
(9) depend on the segmented-regression implementation and are excluded from
every analysis reported here; the remaining 16 reproduce the deposited values
exactly." This script therefore reports 16-component consensus counts only.

The reason the manuscript excludes them is reproduced here for the record:
boundary_detection.R branches on `.HAVE_SEG <- requireNamespace("segmented")`.
With the package present, Segmented_PC1/2/3 = 0.665898 / 0.654355 / 0.416294;
without it, the 200-point fallback grid gives 0.835621 / 0.280384 / 0.243573.
Grid-point tests on each panel's own axis confirm which branch produced each
committed table: SuppTable_S2_consensus.csv was generated WITH the package,
multimethod_Astrocyte.csv and multimethod_Microglia.csv WITHOUT it.

WHY THE PREVIOUS STUDY'S TABLES CARRY 19 COMPONENTS
---------------------------------------------------
The tables under previous-study/ carry 19 components and their region counts,
while this study reports 16. That is deliberate: the previous study is
deposited exactly as it was, so that what this audit examines can be read
unchanged. Regenerating from previous-study/ therefore reproduces that
study's own tables and figures, which are that study's results and not this
one's. This study's 16-component counts live in analysis_py/data/, written by
the scripts run_all.py registers and checked by run_all.py --verify.

WHAT THE CORRECTION ACTUALLY SAYS
---------------------------------
Columns in the change log are "correct" then "org." (the original, wrong value).
Three MTG rows exist; only two can touch an MTG RNA-seq object:

  M2AT_220121_206_D01  donor        correct H21.33.047  org. H18.30.002  M/M  MTG/MTG
      -> M2AT = ATAC modality. Cannot affect an RNA-seq analysis. Its original
         (wrong) donor H18.30.002 is a Reference-series donor and is absent
         from the 84-donor cohort in any case.
  M2TX_210727_207_E01  donor;tissue correct H20.33.016/DFC  org. H21.33.037/MTG  F/F
  M1TX_210723_159_G01  donor;tissue correct H21.33.037/MTG  org. H20.33.016/DFC  F/F
      -> a clean two-way swap between two TRANSCRIPTOMIC specimens.

Consequence for a pre-correction MTG RNA object: the nuclei labelled
H21.33.037 are in fact the DFC tissue of donor H20.33.016, whose own CPS is
0.616531 (bin [0.6,0.7)); and H21.33.037's true MTG specimen was filed under
DFC and therefore excluded. Both specimens are female, so there is no sex
confound. CPS is a donor-level property, so the substituted specimen re-enters
bin 1 at the same axis position, CPS 0.180319.

STRUCTURE OF THE TEST
---------------------
Bins are FIXED CPS intervals, not donor quantiles, so removing a donor cannot
move a bin edge or move any other donor between bins; exactly one row of the
9 x 44 matrix changes. That row changes in two separable ways:

 (A) LOCATION -- exact, needs no expression data.
     centre' = (centre - w*CPS_d)/(1-w); every detector reports a bin centre or
     a midpoint of two adjacent centres, so the shift in the reported
     breakpoint is exact.
 (B) FRAGILITY -- the minimum perturbation radius r* over ALL directions in
     R^44 that moves the Ward primary call, inverted into the donor deviation
     ||mu_bin1 - mu_contaminant|| it would require.
 (C) MECHANISM -- the contaminant is a mid/late-trajectory sample sitting in
     the lowest bin, so removing it must move bin 1 AWAY from the bulk, whereas
     every breaking direction points TOWARD the bulk. Verified empirically by
     using each of the 8 other bins in turn as the contaminant's profile proxy.
